# Impression of anatomical specificity in case-control Lesion Network Mapping of post-stroke networks: A reply to *Petersen et al.*

**DOI:** 10.64898/2026.12.11.773241

**Authors:** Ilan Libedinsky, Luca Cocchi, Sebastian Quiroz Monnens, Martijn P. van den Heuvel

**Author notes:** **Author correspondence:** Martijn P. van den Heuvel, PhD, De Boelelaan 1085, Amsterdam, 1081 HV, The Netherlands.

## Abstract

Lesion Network Mapping (LNM) is a method used to identify anatomically specific brain networks underlying psychiatric and neurological disorders. Recent work examining the methodological basis of LNM^1^ showed that the projection of lesions onto a normative connectome repeatedly samples the same connectivity matrix across datasets, readily presenting the brain’s basic networks as disease-specific circuitry. Petersen et al. suggested that a *symptom-anchored case-control* study design is the key step to ensure specificity of the derived LNM networks. Here, we show that a case-control LNM can be expressed as *D = (M_A_ − M_B_)C*, and therefore similarly remains constrained by the structure of the normative connectivity matrix *C*. We show that re-analyzing cognitive-domain networks under other contrasts readily results again in repetitive LNM networks. In addition, the LNM networks depend critically on the choice of reference control group. A case-control study design in LNM may alter the visual appearance of LNM networks, but a fundamental dependence on the normative connectome limits the ability to detect truly disease-specific effects.

## Introduction

Lesion network mapping (LNM)^2^ is a framework that links lesion locations and other brain coordinates to symptoms and disease states by projecting them onto normative functional connectivity to identify anatomically specific brain circuits underlying neurological and psychiatric symptoms.

An investigative study of the LNM method^1^ indicated that LNM-derived networks largely reflect generic connectome structure, limiting the method’s objective of delineating anatomically specific disease brain networks. Comparing LNM maps across studies demonstrated high similarity among reported networks for unrelated conditions, often with correlations of r = 0.6– 0.8^1^, overlap approaching an upper test-retest ceiling of functional connectivity^3,4^.

This repetition arises from the method: LNM projects lesion locations *M* onto a single normative connectome matrix *C*, *LNM* ∼ *MC*^1^. This limits the method’s possible outcomes to patterns only available in matrix *C* and readily presents standard properties of healthy brain connectivity as disease-specific circuitry. The matrix average (“degree”) of *C* represents one such dominant pattern, alongside the axes of variation of matrix *C* when contrasts between maps are examined^1,5^. This gives rise to the appearance of specificity in LNM: Lesion-derived networks may appear different from one another and therefore ‘specific’ when studied in individual studies, yet highly similar patterns are evident when compared across studies and lesion contrasts.

In a recent contribution, Petersen et al.^6^ argue that the use of a *symptom-anchored case-control study* design is critical, and when included, this step defines anatomical specificity of the obtained lesion network. They examine brain circuits proposed for post-stroke cognitive impairment^7^ and argue that the validity and anatomical specificity of the LNM-derived networks depend critically on the study design used. In particular, they suggest that the symptom-anchored *case-control* study design in which lesion-derived connectivity maps of patients with and without the symptom of interest are contrasted, provides the critical step for obtaining anatomically viable networks^6,8^. They conclude that case-control LNM overcomes the “connectome-driven convergence”^6^ and ensures anatomical specificity of LNM circuits.

The variable terminology used in LNM studies may make the steps and variants of the method appear more distinct than they are, possibly leading to the misunderstanding that contrast analyses are distinct from other steps in the LNM pipeline. In LNM, lesion-derived functional connectivity (fc) maps are obtained through projecting the lesions onto the connectome matrix *C*, *LNM ∼ MC*. Case-control specificity testing applies the same operation twice, once for the group of interest A and once for a control set B, and subtracts the resulting connectivity maps. This contrast may be implemented as a two-sample t-test in standard specificity testing^8,9^, by means of group-label permutation as suggested by Petersen et al. in an earlier version of their study^10^ or by means of a GLM as used in the symptom LNM (sLNM) variant of the method^1^. Mathematically, these approaches are equivalent formulations of performing the same contrast between rows of *C^11^*; when applied to lesion sets, the three implementations yield virtually identical results (r ≥ 0.99). Accordingly, specificity testing, sLNM and case-control networks remain constrained by the patterns available in *C,* similar to standard LNM^11^.

Case-control procedures are a powerful and often used study design, making the suggestion of including them in LNM thoughtful and worth examining. In their recent study, Petersen et al.^6^ reanalyze a rich dataset of 2,950 stroke patients across 12 cohorts. They compute case-control lesion-derived connectivity maps between a large set of cognitively impaired (group A: *M_A_*) and unimpaired (group B: *M_B_*) patients for six cognitive domains (e.g. attention/executive, processing speed, verbal memory; **Figure 1A**). They report that conventional sensitivity LNM yields highly similar networks across the six domains (mean *r* = 0.98, **Figure 1B**), whereas a *case-control* LNM study design yields networks with less overlap (mean *r* = 0.55, **Figures 1A, C**). They take this reduction in correlation as evidence for anatomical specificity of the derived post-stroke cognitive networks^6^.

**Figure 1.**
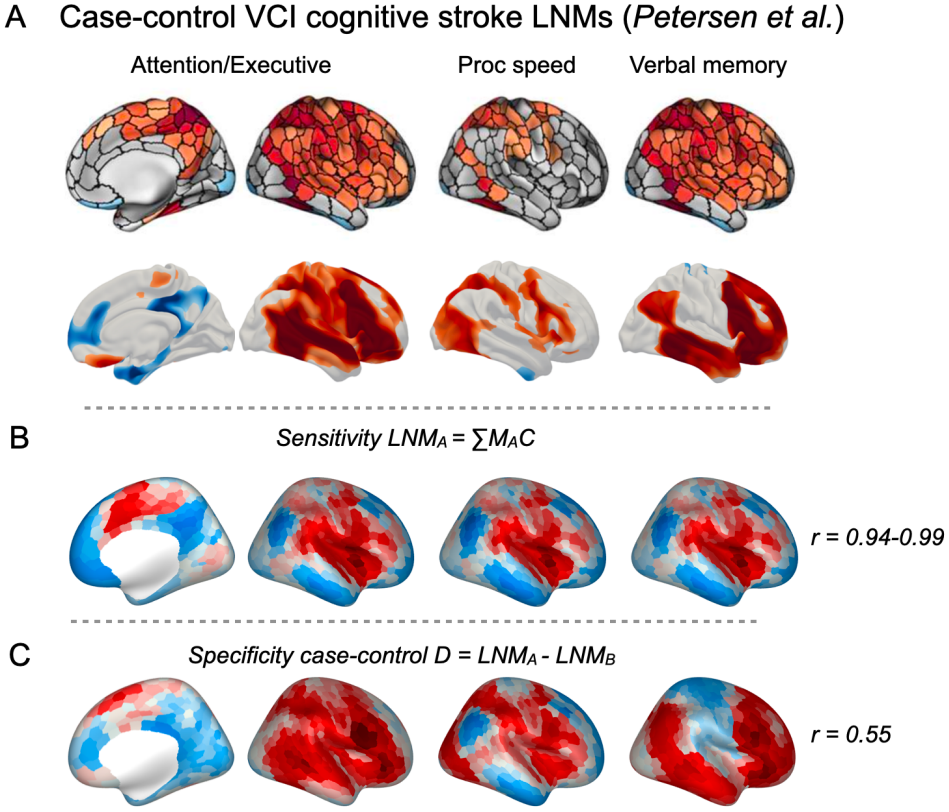
Case-control VCI post-stroke cognitive LNM networks. **(A)** Thresholded case-control post-stroke cognitive LNM networks for attention/executive functioning, processing speed and verbal memory, three of the six cognitive-domain networks derived from the VCI stroke dataset by Petersen et al. using the proposed case-control LNM study design. Panels are reproduced from Petersen et al.^6,7^. **(B)** Unthresholded sensitivity LNM maps of the impaired patient groups (LNM_A_) for the same three domains (data: beta.nii.gz files from the original study resource; https://osf.io/puq36/). (C) Unthresholded case-control specificity maps (D) corresponding to the networks in A (data: beta.nii.gz contrast files from the original study resource; https://osf.io/puq36/). Petersen et al. report a mean correlation of r = 0.98 among the sensitivity maps and r = 0.55 among the case-control specificity maps.

Below, we study the case-control design in terms of *M* and *C^1^*. We discuss that a case-control setting in the context of LNM continues to operate solely within the same connectome dataset, with a case-control design only subtracting two LNM maps. We show that this step effectively replaces the operation *MC* by *(M_A_ − M_B_)C*, reducing the procedure to an operation of the same form, *MC.* We re-examine the post-stroke cognitive-domain networks presented by Petersen and colleagues and show that they are not anatomically specific.

## Results

### LNM sensitivity testing

LNM involves projecting lesions associated with a symptom of interest (e.g. psychosis^12^ or cognitive impairment^6,7^) onto a normative connectome dataset^2,13^. For each lesion *m*, the fc profile is derived from healthy subjects in the used normative connectome dataset and subsequently aggregated across lesions by averaging the derived lesion fc profiles^2^. This is formalized by *LNM = ΣMnC*^1^, where *Mn* is a lesion and set size normalized version of the lesion matrix, *M* for short, and *C* the voxel- or region-wise normative functional connectivity matrix^1^. This operation—also referred to as the *sensitivity step* in LNM—formally describes the procedure implemented in common LNM toolboxes^1,6,14^.

### LNM case-control study design

In the proposed *case-control* or *contrast* study design the same operation *MC* is performed twice: First, for a lesion group of interest of group A (e.g., patients with impairment in the studied cognitive domain), and second, for a control lesion set group B (e.g., patients with no impairment in the examined domain). The case-control specificity step involves *contrasting* the two sensitivity maps, which effectively involves comparing the means of two aggregations of rows from the same matrix *C*, *D = mean(rows of C matching Group A) − mean(rows of C matching Group B)^11^.* Expressed in terms of *M* and *C*, *D = mean(M_A_C) − mean(M_B_C),* or *M_A_C − M_B_C* in shorter notation (**Figure 2A**).

**Figure 2.**
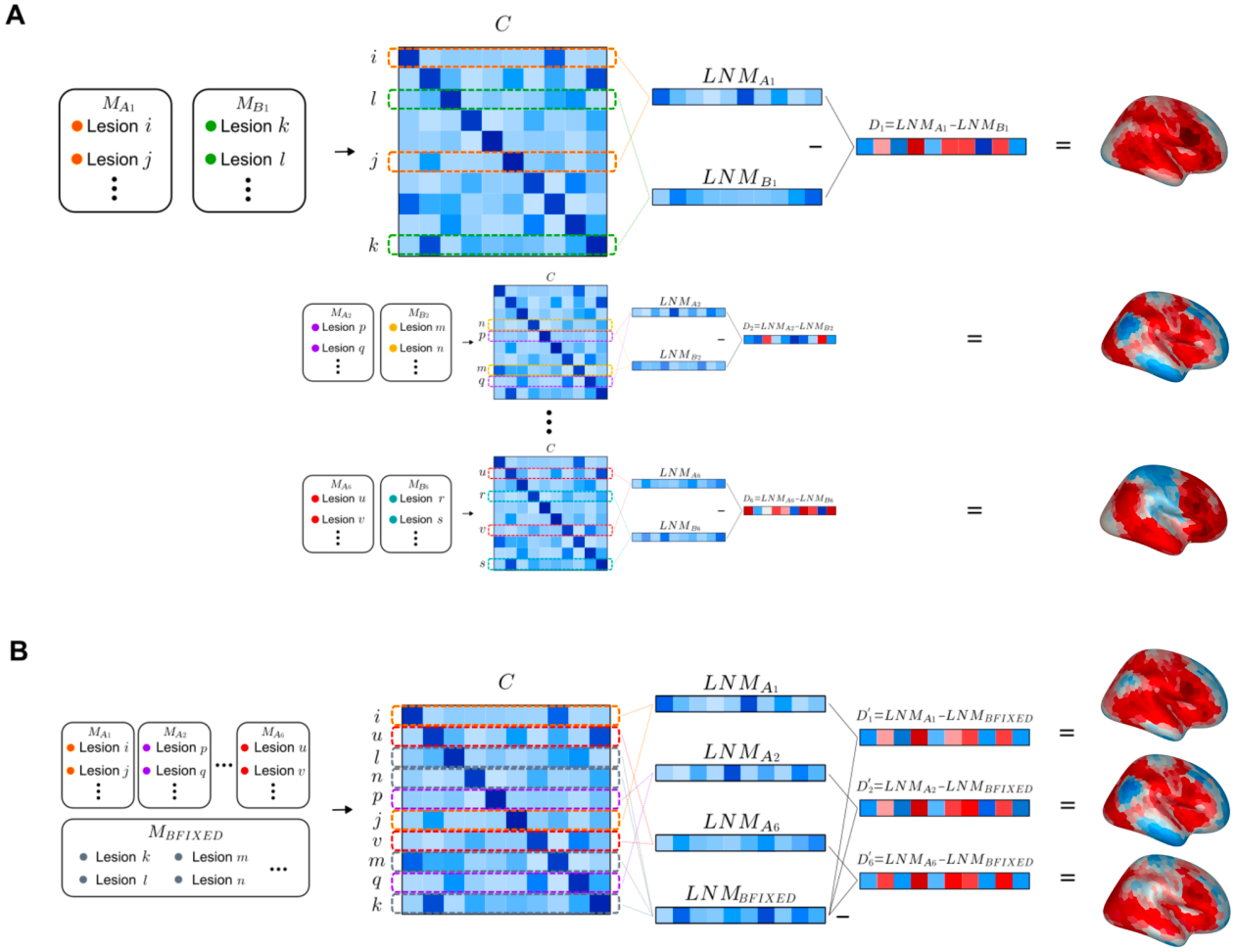
Steps of the case-control study design for LNM. **(A)** Panel A shows the case-control LNM design applied separately to each of the six cognitive domains. Lesion-derived functional connectivity maps of post-stroke patients with impairment in the domain of interest (group M_A_) are compared with those of patients without impairment in that domain (group M_B_). The corresponding LNM maps are given by M_A_C and M_B_C, with M_A_ and M_B_ normalized lesion matrices and C the normative connectivity matrix. The case-control contrast is D = M_A_C − M_B_C. Each group A1–A6 is paired with its corresponding control group B1–B6. **(B)** Panel B shows the alternative design in which a single fixed control group B is used for all six domains, providing the same reference M_BFIXED_C for each case-control contrast.

In a group-label permutation approach as first proposed by Petersen et al.^10^, *D* is the main contrast of investigation and compared to an empirically estimated null distribution of effects; in a two-sample t-test formulation as proposed in standard specificity testing^8^, *D* is scaled by means of the pooled standard error of the two groups, and compared against a standard distribution to assess statistical inference. The two implementations yield virtually identical results (r = 0.99).

One can also implement *M_A_C − M_B_C* in a linear model^6^, *Y = β0 + Xβ + ε*, with *Y = M_AB_C*, where *M_AB_* is the combined lesion matrix of group A and group B, and *X* is a vector encoding case-control group membership. The fitted coefficient *β* associated with the group regressor then captures the same group difference at each voxel (*beta.nii.gz* in^6^). Using standard 0/1 group coding, *β* corresponds to *M_A_C − M_B_C*, as obtained with the two-sample t-test implementation used in standard LNM specificity testing^8,11^. More compactly, the case-control LNM contrast map *D* can also be formulated as *D = 1^T^(M_A_ − M_B_)C*, or *D = c^T^(M_AB_)C*, with *c* a group coding vector. These are only implementation choices rather than different analyses, and yield identical spatial maps (r = 1.00).

### LNM case-control maps are similarly determined by the standard properties of C

These formulations make clear the close relationship between the steps performed in sensitivity, specificity, and the proposed case-control testing in LNM: Standard LNM maps derived by *MC* primarily involve the addition of rows of *C*, whereas specificity and case-control testing derived by *(M_A_ − M_B_)C* involve a mix of addition and subtraction of rows in *C*. This brings back into focus the central limitation for LNM: Sensitivity and case-control specificity testing are a linear operation on the rows of *C,* which leaves their outcomes inherently driven by the structure that is available in matrix *C*. Computing a case-control contrast *D* does not provide a new or unique pattern, but describes only a re-weighting of the same standard patterns of *C^3^*. A case-control study design may change the appearance of an LNM circuit, but computing a contrast within *C* does not create a pattern that is independent of *C*, which is the core disease-specificity problem in LNM.

### Case-control LNM designs are dependent on the lesions-of-interest <u>and</u> the lesions-of-non-interest

A case-control LNM design essentially subtracts two standard LNM maps from each other, *LNM_A_ − LNM_B_*. This makes explicit that the case-control contrast map equally depends on the lesion set of interest *M_A_* of group A, as well as on the control set *M_B_* of group B.

The control group B may be defined as a heterogeneous mixture of lesions associated with different symptoms, providing a stable baseline across datasets^12,15,16^. Alternatively, as in the studies by Petersen et al.^6,7^ and later similarly reformulated by Cui et al.^17^, it may consist of a carefully selected control group representing a specific control condition, such as patients with similar stroke lesions who do not exhibit the symptom of interest^6^. In this latter setting, the resulting map and its apparent specificity necessarily depend on the choice of control lesions: Even with *M_A_* held fixed, using a different set of control lesions *M_B_* may change *D* and therefore the inferred LNM network. This may make two otherwise identical networks appear distinct, and therefore ‘specific’, but with this difference primarily driven by different control groups. This is undesirable if the resulting map is interpreted as an intrinsic circuit for symptom A, because the inferred network is inherently relative to the particular control group being contrasted. We examine this consequence below in the context of the presented cognitive LNM networks.

### Empirical analysis of the case-control LNM study design

We re-examined the presented post-stroke case-control LNM networks for the six cognitive domains^6^ (**Figure 1A**, **Figure 3A**). Lesion masks or standardized MNI coordinates of the lesions were unfortunately unavailable on request, but the *beta* and *t-stat* group maps of the six cognitive groups of the VCI stroke dataset were available (*beta.nii.gz* from the study repository; labelled *LNM_A1_–LNM_A6_* and A1*–*A6 in short), together with the case-control LNM contrast maps (*D1–D6, beta.nii.gz;* source: https://osf.io/puq36/). We downloaded the maps and used them in the following analyses.

**Figure 3.**
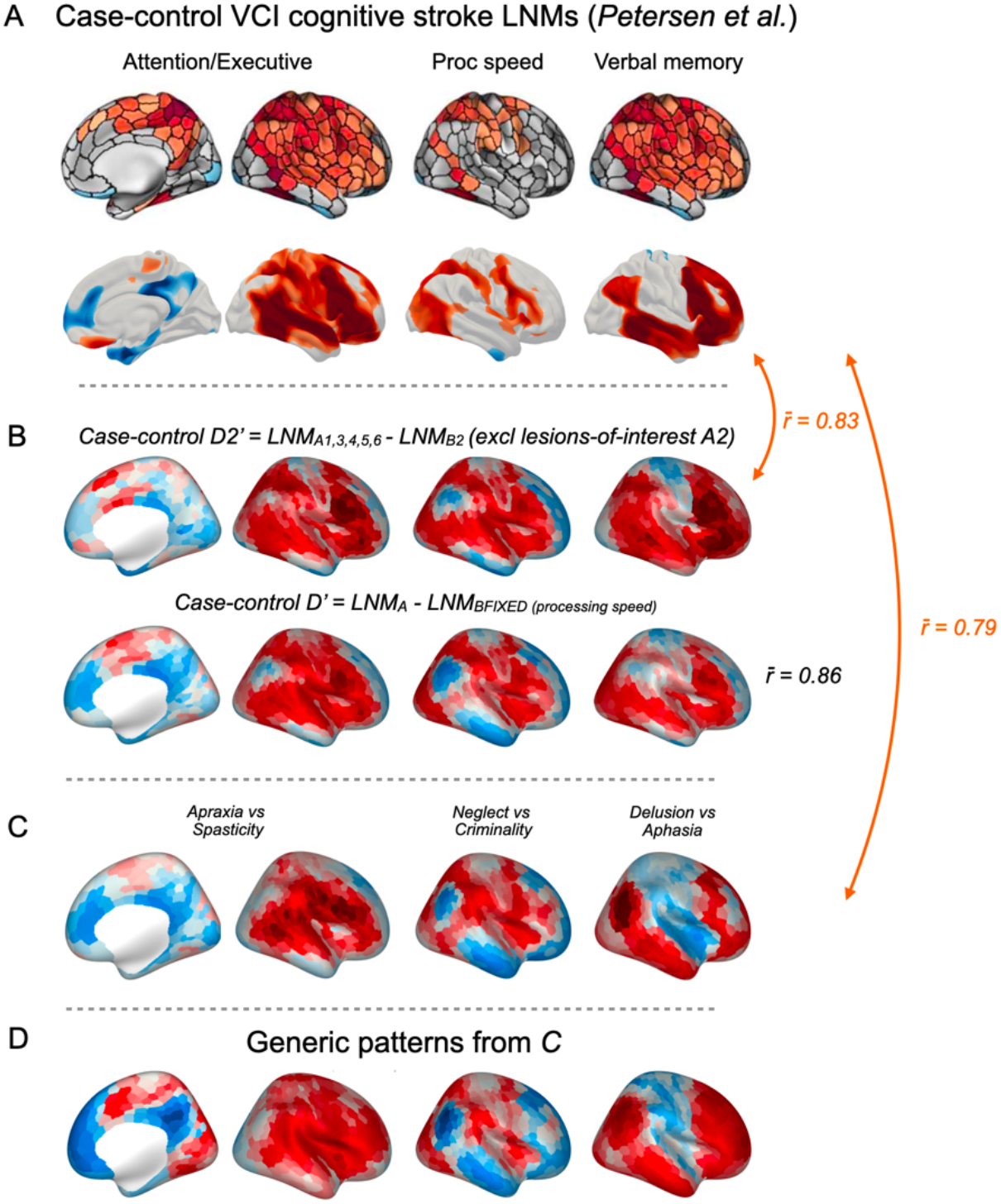
Case-control cognitive networks derived from controls and a fixed control group. **(A)** Three of the six case-control post-stroke cognitive LNM networks, as in Figure 1. **(B)** Alternative case-control LNM networks obtained by excluding the lesion set of interest, averaging the remaining sensitivity maps, and contrasting this map with the condition-specific control group. The resulting maps remain highly similar to the original case-control networks, indicating a strong contribution of the selected control group. When the six lesion sets are contrasted with the same fixed control group (BFIXED), the resulting LNM networks again show high similarity across cognitive domains (mean r = 0.86). **(C)** Post-stroke cognitive networks shown in A compared with case-control maps derived from unrelated lesion-group contrasts, demonstrating that highly similar spatial patterns can be obtained from alternative contrasts. **(D)** Reconstruction of the post-stroke cognitive networks in A with standard generic patterns of the normative connectome C.

Consistent with Petersen et al., we found that the standard LNM circuits (*LNM_A_* for A1*–* A6, **Figure 1B**) show high similarity across the six cognitive domains (Petersen *et al.*: r = 0.98, replicated: 0.99). Comparing them against the standard factors of *C* (e.g. subcortical, whole-brain degree, modules, and basic gradients, see^1^) revealed that the six standard LNM circuits are largely determined by these basic factors (R^2^ = 0.94*–*0.96), consistent with other LNM networks^1,11^. Next, Petersen et al. report that case-control LNM maps, *D1–D6,* derived under their case-control study design show lower similarity (*r* = 0.55, replicated: 0.48; atlas-level: 0.26, **Figure 1C**), and take this reduction as evidence that the revised cognitive *D1–D6* networks now show anatomical specificity for the six cognitive domains studied in the VCI stroke dataset.

We examined the presented A1–A6 and case-control D1*–*D6 maps in more detail. In particular, with each of the six case-control contrast maps defined as a linear difference *LNM D1* = *LNM_A1_ − LNM_B1_, LNM D2 = LNM_A2_ − LNM_B2_*, etcetera, and the sensitivity maps *LNM_A1_, LNM_A2_* being highly similar (i.e. the reported r = 0.98), the reduced similarity among the resulting *D1–D6* maps may not necessarily arise only from differentiation of the lesion sets of interest, but may instead also reflect differences among the used control groups of the six conditions.

We reconstructed the beta maps corresponding to the six control groups, *B1–B6*, from the relation *LNM_B1_ = LNM_A1_ − D1*, and examined the effect of cross-referencing the lesion and control maps across the six cognitive domains. If the derived case-control circuits *D1–D6* are interpreted as specific circuitry associated with the cognitive domain and carefully collected lesion sets of interest, the resulting LNM maps should be driven primarily by differences associated with the impaired group and not depend on the particular choice of the control group (i.e. the patients without the examined symptom). A case-control LNM circuit for processing speed, for example, should mainly reflect information from patients with impaired processing speed, rather than being determined by the specific group of control patients selected because they show no processing speed impairment.

The opposite is observed. Averaging the patient maps *LNM_A_* across A1–A6 into a single map (excluding the condition-of-interest itself, e.g. A3 corresponding to processing speed), and subtracting the control map related to the group of interest (e.g. B3, *LNM_B3_*) from this average, i.e. *D3′ = mean(LNM_A1,2,4,5,6_*) *− LNM_B3_*, resulted in a network map highly similar to those derived for processing speed (*D3 vs D3′*, r = 0.92; **Figure 3B**), despite the lesions associated with processing speed impairment now being excluded entirely from the analysis. The same effect was observed for the other domains. For example, the attention/executive function map D1 can similarly be recovered in the absence of attention/executive lesions, using only the control map B1 (i.e. *D1′ = mean(LNM_A2,3,4,5,6_) − LNM_B1_*; r = 0.96; mean correlation of r = 0.89, across all six domains).

Using varying control groups across the six cognitive domains can make the case-control specificity LNMs appear more distinct than they are. We examined this by testing the six *LNM_A_* maps against a single fixed control set instead (**Figure 2B**), a common practice in standard LNM specificity testing^8^. We used two approaches, (*i*) averaging B1–6 maps into one single control group, as well as using (*ii*) the ATLAS stroke-lesion dataset as a large external control set^18^, matching the lesion type of the VCI dataset. In both cases, using this fixed control design (i.e. *D1′ = LNM_A1_ − mean(LNM_B1–B6_)* and *D1′ = LNM_A1_ − LNM_BFIXED_*), rather than the domain-specific control groups, resulted again in high similarity of derived LNM networks (r = 0.84 and r = 0.96, respectively; **Figure 3B**). This follows directly from the linear formulation of the case-control contrast: When the same *LNM_BFIXED_* ∼ *M_BFIXED_C* pattern is subtracted from each of the sensitivity maps *M_A1_C*, *M_A2_C*, yielding *D1′* = (*M_A1_ − M_BFIXED_)C, D2′ =* (*M_A2_ − M_BFIXED_)C*, etcetera, much of the similarity observed among the standard sensitivity maps is retained.

### Case-control specificity maps remain shaped by the standard properties of C

Petersen et al. support anatomical specificity partly by showing that the standard LNM circuits correlate with degree of *C* (r = 0.58), whereas the case-control LNM circuits showed a weaker correspondence (r = 0.48). This reduction in correlation is consistent with attenuating a *mean(C)* pattern performed by the case-control study design. A mathematical derivation of this is provided in^11^, describing that a standard case-control specificity design with a large heterogenous control group approximates *LNM ∼ LNM_A_ − mean(C).* Nevertheless, reducing one pattern in *C*, here “degree”, does not imply that the corrected maps are ‘free’ from the structure of *C*. Instead, the six presented case-control cognitive LNM networks continue to strongly reflect the standard patterns of *C*. We examined this as follows. The full case-control LNM maps were reported for each cognitive domain (*beta.nii.gz* as well as the provided *tstat.nii.gz* files, source: https://osf.io/puq36/) and compared against the standard properties of *C*. A linear model of the standard factors of matrix *C* (54 subcortical and 1000 cortical areas; subcortical and whole-brain degree, modules and standard gradients^1^) explained on average 65% of the spatial variance of the cognitive-domain networks (beta: R^2^ = 0.54–0.82; t-stat: R^2^ = 0.52–0.71; **Figure 3D**), similar to what was reported for standard specificity LNM networks^1^. Case-control maps therefore remain largely predictable from the elementary properties of the used normative connectome dataset *C*.

### Case-control LNM maps are not specific

We further examined anatomical specificity directly by comparing the proposed post-stroke cognitive-domain networks with case-control LNM maps derived from unrelated clinical contrasts. We computed case-control LNM maps across pairwise contrasts of lesion sets drawn from 67 different lesion datasets spanning a wide range of neurological and psychiatric symptoms (n > 1000 lesions and lesion coordinates, across 67 datasets, described in ^1^). These examples included clinically sensible as well as many clinically non-sensible pairings—for example, lesions associated with criminality contrasted with lesions associated with neurogenic stuttering—because there is no a priori biological reason why such unrelated contrasts should yield meaningful spatial patterns resembling those described for the cognitive domains.

Against this broad reference space, the six post-stroke cognitive-domain maps showed little evidence of anatomical uniqueness: Each of the six networks showed high spatial correlations with maps obtained from unrelated lesion contrasts (**Figure 3C**). For example, the presented post-stroke LNM cognitive circuit for attention/executive impairment (**Figure 1A**) shows high similarity with the case-control map computed for lesions associated with apraxia^19^ contrasted with those associated with spasticity^20^ (*r* = 0.90), delusion^21^ and parkinsonism^22^ (r = 0.87), or neglect syndrome^23^ and ataxia^24^ (|r| = 0.87). Similarly, the proposed post-stroke cognitive circuit for processing speed is readily reproduced by other case-control contrasts, for example, between lesions associated with creativity^25^ and dystonia^26^ (|r| = 0.79), Alice in Wonderland syndrome^27^ and amnesia^28^ (r = 0.85), or addiction^29^ and OCD^30^ (|r| = 0.85). These were not isolated examples. The attention/executive-function map, for example, overlapped with 98 of such alternative case-control contrasts at |r| > 0.7, and comparable results were observed across the other cognitive-domain maps (mean = 94 across all domains). Thus, although case-control analysis using unique control groups may reduce the similarity among domain maps themselves, the resulting maps are nevertheless not anatomically unique when evaluated against a broader set of networks and contrasts obtainable using the same case-control study design. Anatomically similar networks are readily derived by contrasting lesion sets associated with various other clinically unrelated conditions.

We examined the broader set of case-control LNM maps and observed that the resulting maps occupied a restricted and repetitive spatial solution space. PCA across 2,211 computed case-control maps showed that five components together explained 89% of the spatial variance across these maps, with these dominant components strongly aligned with the standard properties of *C* (e.g. first 3 PCs, |r| = 0.7–0.9). Consistent with this repetition in the case-control LNM contrast maps, the linear model containing the standard properties of *C*^1^ explained on average 90% (s.d. = 7%) of the spatial variance in the case-control LNM maps. Applying a case-control design in LNM therefore does not generate a broad new repertoire of anatomically distinct networks; rather, contrasts between clinically related and unrelated lesion sets repeatedly reproduce the same limited set of connectome-derived spatial patterns.

## Discussion

The studies by Petersen and colleagues are valuable contributions to the LNM discussion, bringing together several important statistical concepts in the context of LNM. They sharpen an important point on statistical inference and anatomical specificity. Petersen et al. earlier proposed symptom-label permutation as a key solution to connectome-driven convergence^10^, suggesting that group label permutation preserves the covariance imposed by the normative connectome while separating symptom-related effects from this background structure. Group-label permutation and a parametric two-sample t-test as used in standard specificity testing are two formulations of the same contrast and produce nearly identical maps, as do implementations using a general linear model (GLM), such as the sLNM variant of the method^11^. This led them to conclude in later versions of their study^6^ that the principal determinant is the case-control contrast rather than permutation testing. Permutation tests are highly valuable tools for statistical inference in neuroimaging and network neuroscience studies, but do not, by themselves, provide information on specificity in LNM studies.

The second valuable point made by the work of Petersen et al. is that a statistically significant case-control contrast answers a different research question from whether the resulting network is specific to the symptom under investigation, a core objective of disease network mapping. In LNM, cases and controls are projected through the same normative connectivity matrix *C*, and their contrast *D = (M_A_ − M_B_)C*, therefore remains determined by the rows of *C*. A case-control study design can suppress a shared component between LNM maps—e.g. matrix-average or degree or another shared component—and produce maps that appear substantially different from conventional sensitivity maps with statistically significant effects, but it does not create a new map outside the standard patterns of *C* from which both groups are derived.

This inherent constraint is important because *C* is structured and low-dimensional^3,5,31^. Sensitivity procedures in LNM, expressed as *MC,* preferentially reflect the shared mean structure of *C*, and case-control contrasts (*M_A_ − M_B_)C* emphasize the principal axes along which connectivity in *C* varies. The number of distinct outcomes that can emerge from *MC* or *(M_A_ − M_B_)C* operations on a low-dimensional *C* is limited, with repetition readily occurring when different lesion and symptom sets are examined across studies. The re-analysis of the empirical stroke data illustrates this consequence: The same ‘networks’ can readily be obtained from contrasts between lesion sets associated with completely different and clinically unrelated conditions. This illustrates that reduced similarity within a small set of selected cognitive functions should not be interpreted as anatomical uniqueness. A more stringent test would be to examine whether the cognitive networks remain distinguishable from the broader distribution of maps obtainable using similar case-control procedures across unrelated lesion and disease datasets.

The work of Petersen and others^6,10,17,32^ makes explicit that LNM networks may change depending on the study design used—whether one reports sensitivity maps or case-control contrasts—but, also *within* the case-control framework, depending on the exact choice of the control group. Earlier analysis identified dorsal and ventral attention systems as post-stroke cognitive-domain networks^7^. An equally sensible design, the same case-control study design^6^ but with an external control group, may yield different networks and thereby change the interpretation of what these networks represent for the cognitive domain under study. In a case-control LNM design, a network described as, for example, the “depression network” or the “processing speed network” depends on the analytical design and on the comparator chosen for that study. This becomes crucial when LNM maps are proposed to identify treatment targets: A peak or circuit whose location depends on the analysis formulation and the selected control population provides a fragile basis for defining clinically actionable stimulation sites. Proposed targets should demonstrate stability and robustness across study designs and plausible alternative control populations before being interpreted as symptom-specific anatomical targets.

Taken together, case-control designs may provide thoughtful statistical inference in LNM, but they do not, by themselves, solve the problem of repetition among LNM maps. Finding a significant contrast shows that two lesion groups may project differently through the used normative connectome matrix, not that the resulting network is specific to the symptom or cognitive domain of interest. Both groups remain constrained by the same structured low-dimensional connectome matrix *C*, so examining specificity requires comparison against alternative controls, unrelated conditions, and a broader range of maps obtainable from the same connectome.

This discussion suggests a different conceptual direction. Rather than searching for one isolated network for every condition, symptom, cognitive domain, or disorder, it may be valuable to consider the alternative hypothesis that a relatively small number of basic brain networks contribute, in different combinations and proportions, to a wide spectrum of cognitive abilities and domains. Future work may be directed toward quantifying how shared network components, lesion anatomy, and patient-specific factors combine to explain behavior and symptoms.

## Materials and methods

### Post-stroke cognitive LNM maps

Published lesion network mapping (LNM) maps were obtained from Petersen et al.^6^, where 2,950 stroke patients were examined across 12 cohorts of the Meta VCI Map Consortium. The original study examined six cognitive domains: attention/executive function, processing speed, language, verbal memory, visuospatial function, and visuospatial memory. Patients were classified as impaired or unimpaired in each domain, and lesion-derived fc maps were compared between the two groups^6^. Unthresholded LNM maps were downloaded from the publicly available study repository (https://osf.io/puq36/). The available data included sensitivity LNM maps for the cognitively impaired groups (A1–A6) and the corresponding case-control contrast maps (D1–D6), provided as beta coefficient images (beta.nii.gz) and t-statistic maps (tstat.nii.gz). Individual lesion masks and lesion coordinates were not available, and analyses of the original post-stroke dataset were therefore performed using the published group-level maps.

### LNM and case-control contrasts

LNM involves projecting lesions onto a normative functional connectome to obtain their corresponding fc profiles^2^. Voxel-wise LNM was originally performed using the Lead-DBS toolbox^14^ and the GSP1000 normative dataset^33^. An equivalent atlas-based implementation was conducted by mapping lesions to the 1,000 cortical regions of the Yeo-Schaefer1000 atlas^34^ and 54 subcortical regions of the Melbourne54 atlas^35^, and selecting the corresponding rows of a normative matrix *C*^1^.

For a lesion set *M*, the resulting group-level LNM map can be expressed as *LNM = MC^1^*, where *M* represents the normalized lesion matrix and *C* the normative connectivity matrix. In a case-control design, lesion-derived fc maps were computed separately for patients with (group A) and without (group B) the symptom of interest. The corresponding contrast was given by *D = M_A_C − M_B_C = (M_A_ − M_B_)C*, where *M_A_* and *M_B_* represent the normalized lesion matrices of the two groups^11^.

### Reconstruction of control maps and alternative case-control designs

For each of the six cognitive domains, the control LNM maps (LNM_B1_ – LNM_B6_) were reconstructed from the published sensitivity maps (LNM_A1_ – LNM_A6_) and case-control contrast maps (D1 – D6), using LNM_Bi_ = LNM_Ai_ − Di. The contribution of the control groups to the resulting LNM networks was examined by computing alternative case-control maps, replacing each domain-specific sensitivity map with the average of the remaining five sensitivity maps, while retaining the original control map. For example, for processing speed (domain 3), the alternative contrast was computed as D’3 = mean(LNM_A1,A2,A4,A5,A6_) − LNM_B3_. Spatial correlations between the original (Di) and alternative (D’i) case-control maps were computed across the six cognitive domains to assess the extent to which the original networks could be recovered without their corresponding domain-specific sensitivity maps.

The influence of the control group selection on the derived LNM map was examined by repeating the case-control contrasts using a single fixed control reference across all six cognitive domains. Two control references were considered: (i) the average of the six reconstructed control maps (LNM_B1–B6_), and (ii) an independent control map derived from lesions in the ATLAS stroke dataset^18^. For each reference, alternative case-control maps were obtained as D’i = LNM_Ai_ − LNM_BFIXED_. Spatial correlations among the resulting six networks were compared with those obtained using the original domain-specific control groups.

### Normative connectome and regression model

A group normative matrix *C* was constructed using resting-state fMRI data from the GSP1000 dataset^33^. Functional time series were mapped to the Yeo-Schaefer1000 cortical atlas and Melbourne54 subcortical atlas and individual matrices were averaged to obtain a group-level matrix comprising 1,054 brain regions^1^. A linear regression model was constructed using the elementary properties of *C* to examine the contribution of normative brain organization to the derived LNM networks^1^, including whole-brain and subcortical degree, four modular connectivity patterns, and the first three principal components of *C*^31^, and brain hemisphere (left versus right). The model was fitted separately to the six sensitivity maps and the corresponding case-control maps, and estimated the proportion of spatial variance explained by the model (R^2^).

### Case-control contrasts across unrelated lesion datasets

Case-control LNM maps were generated from 67 lesion datasets spanning neurological, psychiatric, and behavioural conditions^1^ to examine the anatomical specificity of the post-stroke cognitive networks. Lesions were mapped to the Yeo-Schaefer1000/Melbourne54 atlas, and their fc profiles were extracted from the normative connectome matrix *C*. Specificity contrasts were computed for all 2,211 pairwise dataset comparisons on lesion-derived fc profiles at each brain region. Each of the six case-control cognitive-domain LNM networks was compared with the 2,211 alternative case-control maps.

### Dimensionality of case-control LNM maps

Principal component analysis (PCA) was performed across the 2,211 case-control LNM maps to examine their shared spatial structure. The spatial patterns of the principal components were further compared with the dominant components of the normative matrix *C* using Pearson correlations.

## Notes

### Competing Interest Statement

The authors have declared no competing interest.

### Funding

- European Research Council: 101001062 CONNECT
- Dutch Research Council: VI.C.241.07 NEURODIVERSITY

